# Exploring the accessibility of adaptive pathways of the SARS-CoV-2 spike protein

**DOI:** 10.64898/2026.12.22.776043

**Authors:** M. Carmen Marqués, Brayan Grau, Joao Zulaica, Alicia Forcada-Nadal, M. Luisa Franco, M. Pilar Hernández-Sierra, Rafael Ruíz-Partida, The IBV-COVID19-Pipeline, Nadezhda Shilina, Paula Ruiz, M. Alma Bracho, Anabel Forte, Mireia Coscollá, Marçal Vilar, José L. Llácer, Ron Geller, Santiago F. Elena

## Abstract

The early diversification of SARS-CoV-2 involved repeated changes in the Spike (S) glycoprotein, but the extent to which the resulting phenotypes tracked ancestry, covaried across assays, and were associated with viral fitness remains incompletely understood. Here, we applied phylogenetic comparative methods to 15 pre-Omicron S variants, including Wuhan-Hu1, major variants of concern and interest, and five reconstructed intermediate variants. We analyzed 19 traits describing ACE2 binding, protein stability, viral spread, syncytium formation, serum neutralization, and relative fitness. Phylogenetic signal was generally weak, with thermal stability, cell-based ACE2 availability, and fitness showing the strongest descriptive signals. Phylogenetically independent contrasts organized the non-fitness traits into five modules that cut across experimental assays, revealing coordinated evolution among binding and neutralization parameters. In an exploratory phylogenetic generalized least-squares model, fitness was positively associated with maximum neutralization by vaccinee sera and negatively associated with maximum neutralization by sera from naïve individuals. Evolutionary-model comparisons further supported lineage-specific phenotypic optima for nine traits, including fitness, stability, ACE2 binding, syncytium formation, and viral spread. Together, these results indicate that pre-Omicron S evolution was phenotypically modular and lineage dependent, but only weakly predictable from shared ancestry alone.

## 1. Introduction

From the first months of the COVID-19 pandemic, severe acute respiratory syndrome coronavirus 2 (SARS-CoV-2; species *Betacoronavirus pandemicum*, genus *Betacoronavirus*, family *Coronaviridae*) diversified into genetically and phenotypically distinct variants. During the pre-Omicron period, successive lineages accumulated changes in the Spike (S) glycoprotein that affected viral entry, spread, antibody recognition, and epidemiological success (Obermeyer et al., 2022; Ose et al., 2023; Furnon et al., 2025). Many defining substitutions arose on the S/D614G background (Korber et al., 2020), but their consequences depended on coordinated effects on receptor engagement, conformational stability, proteolytic activation, membrane fusion, and immune escape (Nielsen et al., 2023; Bai et al., 2024; Dadonaite et al., 2024; Wang et al., 2024). Indeed, recent work has shown that key biophysical properties of the S glycoprotein can explain and predict substantial variation in the fitness of SARS-CoV-2 variants, highlighting the importance of integrating multiple phenotypic dimensions when studying viral diversification (Wang et al., 2024). Understanding how these phenotypes were organized across related lineages is therefore essential for explaining the early diversification of the S glycoprotein.

These phenotypes need not evolve independently. Changes that alter ACE2 binding may also affect S conformation or stability, while substitutions that modify fusion or spread can change exposure to neutralizing antibodies. Moreover, associations observed across variants can partly reflect shared ancestry rather than repeated functional coupling. Phylogenetic comparative methods provide a framework for separating these components by asking whether phenotypic resemblance follows the tree, whether changes in different traits remain correlated after accounting for ancestry, and whether distinct parts of the phylogeny are better described by different phenotypic optima (Blomberg et al., 2003; Revell et al., 2008).

A molecular-archaeology design strengthens this comparative approach by combining historically observed variants with experimentally reconstructed ancestral or intermediate genotypes and assaying them in parallel (Dean and Thornton, 2007; Ogawa and Shirai, 2013). The reconstructed genotypes are not used merely to infer unobserved values: they are tangible S constructs with measured phenotypes. Their inclusion expands the sampled paths connecting early variants and permits direct comparison of binding, stability, fusion, spread, neutralization, and fitness within a common phylogenetic scaffold. At the same time, treating reconstructed ancestors as terminal taxa creates a small, non-ultrametric tree with very short or zero-length branches, conditions that require conservative interpretation of comparative statistics and evolutionary-model fits.

Here, we studied a panel of 15 pre-Omicron S variants: Wuhan-Hu1 (B.1); the variants of concern Alpha (B.1.1.7), Beta (B.1.351), Gamma (B.1.1.28.1), and Delta (B.1.617.2); the variants of interest Eta (B.1.525), Iota (B.1.526), Kappa (B.1.617.1), Lambda (C.37), and Mu (B.1.621.1); and five reconstructed ancestral variants (A12, A13, A14, A19, and A20). For each variant, we quantified 19 traits derived from cell-based and biochemical assays, including serum neutralization, cell-based and *in vitro* ACE2 binding, thermal stability, syncytium formation, viral spread, and relative fitness in competition with Wuhan-Hu1.

We addressed four questions. First, which S-mediated traits show phylogenetic signal, and how robust is that signal? Second, which traits covary after shared ancestry is removed, and can this covariation be summarized into nonredundant phenotypic modules? Third, which representative module traits are associated with relative fitness in a phylogenetic regression? Fourth, are trait values better described by a single phenotypic optimum or by optima that differ among predefined lineage regimes? By aligning these analyses with the limitations of a tree with only 15 taxa, our aim was not to reconstruct a global fitness landscape or to prove adaptation from model choice alone, but to identify reproducible patterns of phenotypic organization and lineage dependence during pre-Omicron S evolution.

## 2. Materials and methods

### 2.1 *In vivo* assays

#### 2.1.1 Cells, plasmids and reagents

Human embryonic kidney cells HEK293T were obtained from ATCC (CRL-3216). BHK-G43 were shared by Stefan Pohlmann (German Primate Center) (Hanika et al., 2005), VeroE6-TMPRSS2 were purchased from JCRB Cell Bank (JCRB1819). All cell lines were verified to be mycoplasma free and were maintained in DMEM (ThermoFisher Scientific, Waltham MA, USA) supplemented with 10% fetal bovine serum (FBS; ThermoFisher Scientific) and with antibiotics (penicillin and streptomycin) at 37 °C in a humidified atmosphere containing 5% CO_2_

For expression of SARS-CoV-2 S proteins, the mammalian expression vector pCG1, under the control of the cytomegalovirus (CMV) immediate-early promoter, was used. The pCG1-SARS-CoV-2 Wuhan-Hu1 plasmid was a gift from Markus Hoffmann (German Primate Center) (Hoffmann et al., 2020). All remaining S sequences were generated from amplicons derived from anonymous clinical samples and cloned in place of the Wuhan-Hu1 sequence in this vector either by *Mlu*I/*Pac*I restriction enzyme cloning or by seamless assembly using the NEBuilder^®^ HiFi DNA Assembly Kit (NEB, Ipswich MA, USA). Where required, site-directed mutagenesis was subsequently employed to introduce specific nucleotide substitutions and generate the desired constructs (Supplementary Table S1). All S constructs lacked the terminal 21 amino acids to improve cell surface targeting and compatibility with vesicular stomatitis virus (VSV) pseudotyped systems. All sequences were verified by Sanger sequencing.

VSV antigenome plasmids carrying the S proteins of the indicated SARS-CoV-2 variants were also used in the study (Supplementary Table S1). In these constructs, the VSV G gene in the VSV-G plasmid pMD2.G (Addgene 12259) was replaced by the corresponding S gene (pVSV-S), while an additional transcriptional unit encoding either eGFP (pVSV-S-eGFP) or mCherry (pVSV-S-mCherry) was inserted between the G and L gene positions to facilitate reporter-based detection of infection. Recombinant VSV were rescued in BHK-G43 cells by transfection of antigenomic plasmids, a T7 polymerase plasmid (Addgene 65974) and mammalian codon-optimized helper plasmids encoding the VSV Indiana strain P, N, and L proteins cloned into a modified pIRES vector followed by induction of VSV-S expression with mifepristone. Detailed descriptions of the plasmids and rescue procedure have been by Marqués et al. (2024). All plasmids pertaining to recovery of recombinant VSV are available through the European Virus Archive (numbers 007N-05469 to 007N-05474) and Addgene (231704 to 231707).

#### 2.1.2 Pseudotyped virus production and sera neutralization assays

Pseudotyped viruses were produced as previously described by transfection of HEK293T cells with the relevant S expression vector, followed by infection with VSV encoding GFP and lacking its native glycoprotein (VSV-ΔG-eGFP) (Revuelta et al., 2025). Virus production was assessed by serial dilution and counting of GFP-positive cells at 16 h post-infection (hpi) on a Incucyte^®^ SX5 (Sartorius AG, Göttingen, Germany) live-cell microscope.

Sera neutralization was performed as previously described (Álvarez-Herrera et al., 2025). Briefly, ∼500 focus-forming units (FFU) of pseudotyped virus were mixed with serially diluted sera in a 96-well plate prior to infection of cells. Dose-neutralization data were fitted to a three-parameters Hill function using the R package ‘drc’ v3.0-1. The three parameters describing the neutralization curves were (Table 1): maximum neutralization level (referred as NeutnMaxF and NeutvMaxF depending on the type of sera being from naïve or vaccinated patients, respectively), ED_50_ (logNeutnED50 and logNeutvED50, log_10_-transformed) and the Hill exponents (NeutnHill and NeutvHill).

**Table 1.** List of experimental assays, traits measured in each assay and their identification name as variables in the statistical models.

| **Assay** | **Measured trait** | **Variable name** |
|---|---|---|
| Neutralization with sera from *naïve* patients<sup>1</sup> | Maximum neutralization level (*N<sub>max</sub>*) | NeutnMaxF |
|  | *ED*<sub>50</sub> | logNeutnED50 |
|  | Hill exponent (*H*) | NeutnHill |
| Neutralization with sera from vaccinated patients<sup>1</sup> | Maximum neutralization level (*N<sub>max</sub>*) | NeutvMaxF |
|  | *ED*<sub>50</sub> | logNeutvED50 |
|  | Hill exponent (*H*) | NeutvHill |
| Cell fusion<sup>2</sup> | Initial amount of functional ACE2 (*R*<sub>0</sub>) | AffiMaxF |
|  | Maximum binding rate (*k<sub>on</sub>R*<sub>0</sub>) | logAffiRate |
|  | Half-time to ACE2 saturation (τ) | AffiHalfT |
| Syncytia formation | Area 6 hpi | SyncArea |
| Lysis plaques growth dynamics | Area under growth curves (*AUC*) | PlaqueGrowth |
| Competition against Wuhan-Hu1<sup>3</sup> | Relative fitness (*W*) | Fitness |
| S affinity to ACE2 *in vitro* | First order association rate (*k*<sub>*on*,1</sub>) | kon1 |
|  | Second order association rate (*k*<sub>*on*,2</sub>) | kon2 |
|  | First order dissociation rate (*k*<sub>*off*,1</sub>) | logkoff1 |
|  | Second order dissociation rate (*k*<sub>*off*,2</sub>) | logkoff2 |
|  | Equilibrium constant first order reaction (*K*<sub>*d*,1</sub>) | logKd1 |
|  | Equilibrium constant second order reaction (*K*<sub>*d*,2</sub>) | logKd2 |
| Thermostability S | Melting temperature (*T<sub>m</sub>*) | MeltingT |

<sup>1</sup>$N(x) = N_{max}/\left[1 + \left(\frac{x}{ED_{50}}\right)^{H}\right]$;
<sup>2</sup>$F(t) = \frac{a}{b}(1 - e^{-bt})$, with *a* = *k<sub>on</sub>R*<sub>0</sub>, *b* = *k<sub>on</sub>* + *k<sub>off</sub>*, and *τ* = log2/*b*;
<sup>3</sup>$W = \sqrt[t]{R(t)/R(0)}$, where *R*(0) and *R*(*t*) are the ratios of test to Wuhan-Hu1 viruses in the original inoculum and after *t* passages, respectively.

#### 2.1.3 Cell-cell fusion assay

Cell-cell fusion mediated by the interaction between ACE2 and different SARS-CoV-2 S variants was quantified using a split-Venus fluorescence complementation assay as described by García-Murria et al. (2019). Specifically, the plasmids pBiFC-bJun Nt VFP (Addgene 22012) and pBiFC-bFos Ct VFP (Addgene 22013), encoding the leucine zipper domains of c-Jun and c-Fos fused to complementary N-terminal and C-terminal fragments of the Venus fluorescent protein, respectively, were used as reporter constructs for complementation.

Independent HEK293 populations were generated by transient transfection using Lipofectamine 2000 (ThermoFisher Scientific) according to the manufacturer’s instructions. One cell population was co-transfected with the corresponding pCG1-S expression plasmid and pBiFC-bJun Nt VFP (0.4 μg each), while a second population was co-transfected with equal amounts of pCG1-ACE2 and pBiFC-bFos Ct VFP. In total, twelve independent S-expressing cell populations were generated.

Twenty-four h post-transfection, cells were detached, counted, and mixed at a 1:1 ratio. S-expressing and ACE2-expressing cell populations were subsequently seeded into 96-well plates at a density of 3×10^4^ cells per well in 100 μL of complete medium and incubated under standard culture conditions to allow S-mediated membrane fusion and Venus reporter complementation. For each biological replicate, S-expressing cell populations derived from independently transfected cultures were combined prior to mixing with ACE2-expressing cells.

As a negative control, two cell populations expressing the Wuhan-Hu1 S protein together with either pBiFC-bJun Nt VFP or pBiFC-bFos Ct VFP were mixed.

Fluorescence resulting from Venus reconstitution was monitored using an IncuCyte^®^ SX5. Images were acquired automatically every 2 h for a total of 24 h following cell mixing. Cell-cell fusion was quantified by measuring the integrated GFP fluorescence intensity (GCU·μm^2^/image) for each well. Fluorescence values were normalized to those obtained for the Wuhan-Hu1 S control and expressed as relative fusion activity. All experiments were performed in three independent biological replicates, each including four technical replicates per condition.

Data were fitted to a bimolecular kinetic model describing the union between a receptor (ACE2) and a ligand (S) in which the ligand concentration is assumed to be unlimited compared with the amount of receptor. The model equation is a three-parameters exponential rise to a maximum (Table 1): the initial amount of functional receptor (*R*_0_), referred in the statistical models as AffiMaxF; the maximum binding rate (*k_on_R*_0_), dubbed as logAffiRate in the statistical models (log_10_-transformed); and the half-time for the full saturation of the receptor (τ), or AffiHalfT in the statistical models.

#### 2.1.4 Syncytia formation dynamics

HEK293 cells were seeded in two separate 6-well plates and independently transfected. One cell population was co-transfected with 2 μg of Myc-ACE2 plasmid and 0.2 μg of mRuby plasmid, whereas the second population was co-transfected with 2 μg of the indicated S plasmid variant and 0.2 µg of GFP plasmid. Transfections were performed using polyethyleneimine (PEI; Sigma-Aldrich, Burlington MA, USA) at a DNA:PEI ratio of 1:2 (w/w). Approximately 24 h post-transfection, both cell populations were detached, mixed at a 1:1 ratio, and co-cultured in 24-well plates at a total density of 50,000 cells per well. Cells were lysed or fixed 6 hpi. For immunoblotting, cells were plated in 6-well plates at approximately 80% confluence and analyzed by Western blotting as described below. For the syncytium formation assay, cells were plated onto coverslips pre-coated with poly-D-lysine (10 μg/mL) and fixed with 4% paraformaldehyde. Coverslips were washed three times with PBS and incubated with blocking buffer (PBS containing 1% FBS) for 1 h. Nuclei were stained with 4’,6-diamidino-2-phenylindole (DAPI; Sigma-Aldrich; 1:1,000). Coverslips were then washed and mounted using Mowiol containing DABCO (50 µL/mL). Images were acquired using a Leica SP8 confocal microscope. Syncytia were identified by the yellow signal resulting from the overlap of GFP and mRuby fluorescence, and the syncytial area 6 hpi SyncArea in statistical models; Table 1) was quantified using ImageJ software.

#### 2.1.5 Relative fitness assays

Recombinant VSV stocks were propagated in VeroE6-TMPRSS2 cells. Prior to use, viral preparations were incubated with a neutralizing anti-VSV-G antibody to eliminate residual VSV-G-containing particles originating from virus rescue in induced BHK-G43 cells.

Viral fitness was evaluated by pairwise competition assays. Briefly, VeroE6-TMPRSS2 cells seeded in 24-well plates and grown to approximately 50% confluence were infected with a total of 400 FFU consisting of a 1:1 mixture of a reference recombinant VSV expressing mCherry and the Wuhan-Hu1 S protein, and a test recombinant VSV expressing eGFP and the spike variant of interest. After 2.5 h of adsorption at 37 °C, the inoculum was removed, cells were washed with PBS, and fresh DMEM supplemented with 2% FBS was added.

Twenty-four hpi, supernatants were harvested and viral titers were determined by focus-forming assay. For this, serial dilutions were applied to VeroE6-TMPRSS2 cells and overlaid with DMEM containing 0.5% agar (Sigma-Aldrich) to limit viral spread. Fluorescent foci were quantified 24 h later using an IncuCyte^®^ SX5 live-cell imaging system, allowing independent enumeration of eGFP-positive and mCherry-positive viruses. A second round of infection was similarly performed with 400 FFU/well of the viruses emerging from the first infection and also quantified.

Relative viral fitness (*W*) was calculated from the change in the ratio of test to reference virus between the initial inoculum and the final virus population after the second passage. Fitness values were normalized to those obtained for the recombinant VSV bearing the Wuhan-Hu1 S glycoprotein. *W* was referred as Fitness in the statistical models (Table 1).

#### 2.1.6 Infection spread rate

Viral spread was evaluated in VeroE6-TMPRSS2 cells infected at an MOI of 0.004. After 1.5 h of adsorption, cultures were maintained in DMEM containing 2% FBS and GFP fluorescence was monitored by live-cell imaging every 3 h from 9 hpi until 48 hpi or until saturation of the Wuhan-Hu1 control. Viral spread was quantified as the area under the curve (*AUC*) of log_10_-transformed total integrated GFP fluorescence over time, calculated using the R package ‘desctools’ v0.99.50. *AUC* values were normalized to the mean value obtained for the Wuhan-Hu1 S control in each experiment. *AUC* was referred in the statistical models as PlaqueGrowth (Table 1).

### 2.2 Biochemical characterization of S mutants

#### 2.2.1 Plasmids used for protein production

S protein ectodomain constructs described in Gobeil et al. (2020, 2021) were acquired from Addgene and used as templates to create our constructs (Supplementary Table S1). All constructs used in the *in vitro* assays in this work comprise the S protein residues from 1 – 1208 (GenBank: MN908947), but with the furin cleavage site RRAR (residues 682 – 685) mutated to GSAS. The constructs additionally contain a C-terminal T4 fibritin trimerization motif (GYIPEAPRDGQAYVRKDGEWVLLSTFL), a C-terminal HRV3C protease cleavage site (LEVLFQGP), an 8XHisTag and a TwinStrepTag (WSHPQFEK). Finally, it should be noted that none of the produced variants contain any of the proline mutations at positions 986 and 987 that are prevalently used to stabilize the protein.

Vectors encoding Wuhan-Hu1, Alpha, A13 and A20 variants were acquired from Addgene (164565, 171747, 171751, and 164566). All the remaining S variants were produced by assembling two DNA fragments (IDT, Coralville IA, USA) containing the desired mutations for each variant (see each pair of fragments in Supplementary Table S1). Each pair of fragments, shown at Supplementary Table S1, have overlapping ends (from 14 to 36 bp) between them and with the mammalian expression vector pαH, which is linearized using *Kpn*I and *Bam*HI restriction enzymes. Gene block fragments were then one-step cloned by recombination into pαH using the NEBuilder^®^ HiFi DNA Assembly kit. All constructs were confirmed by sequencing (Macrogen Inc., Madrid, Spain). SnapGene viewer v6.1.2 software was used for visualization and restriction enzyme detection.

#### 2.2.2 Protein production

The N-terminal peptidase domain of human ACE2 (residues S19 – D615) was produced in insect cells, using the plasmids and procedures reported in Ginex et al. (2022).

Expression of the S variants was carried out in Expi293F mammalian cells using a protocol adapted from Hsieh et al. (2020) and described in Gargantilla et al. (2023). In short, large amounts of DNA plasmids were obtained by using Qiagen Plasmid MegaPrep (Qiagen, Hilden, Germany). Then, cells were grown in suspension culture in FreeStyle^TM^ F17 Expression Medium (Gibco, Carlsbad CA, USA) in an orbital shaker at 125 rpm (37 °C and 8% CO_2_), and the culture (1.5×10^6^ cells/mL) was transfected in a 1:3 ratio mixture of DNA plasmid (1 mg/mL) and PEI MAX^®^ Transfection Reagent (Polysciences, Warrington PA, USA). Prior to the transfection, DNA and PEI were diluted to 20 and 60 μg/mL, respectively, in Freestyle F17 medium and incubated separately for 5 min at room temperature. Then, the solutions were mixed and incubated 10 min before adding to the cells. Transfected cultures were harvested 4 days after transfection and S protein was purified from the culture medium, separated from the cells by two rounds of centrifugation (10 min, 500 g; 30 min, 15,000 g), and supplemented with 20 mM imidazole and filtered through a 0.45 μm filter. A peristaltic pump was used to apply the culture supernatant (∼1 L) to a 5 mL HisTrap^TM^ Excel column (Cytiva, Marlborough MA, USA) equilibrated with 20 mM Na-HEPES pH 7.2, 250 mM NaCl (buffer A). The column was then mounted in a Bio-Rad FPLC, washed twice with buffer A supplemented with 75 and 125 mM imidazole respectively, and eluted with 0.5 M imidazole in buffer A. Fractions containing S protein (analyzed by SDS-PAGE 8 %) were pooled and concentrated to 0.4 mL by centrifugal ultrafiltration using a 100 kDa cutoff Amicon^®^ Ultra membrane (Merck, Burlington MA, USA). S protein was then further purified by size exclusion chromatography (SEC) using a Superose^®^ 6 Increase 10/300 GL (Cytiva) pre-equilibrated with 10 mM Na-HEPES pH 7.2, 150 mM NaCl (SEC buffer), collecting 0.3 mL fractions, of which those containing S protein were pooled and concentrated by centrifugal ultrafiltration (Amicon^®^ Ultra membrane 100 cutoff membrane). Samples were aliquoted, flash-frozen in liquid N_2_ and stored at −80 °C. Protein concentration was determined spectrophotometrically from the optical absorption at 280 nm, using a sequence-deduced (EXPASY tool, https://www.expasy.org) mass extinction coefficient (1%) of 10.29 L/g/cm.

#### 2.2.3 ACE2 binding affinity assays *in vitro*

Binding assays of ACE2 to Strep-tagged S proteins were performed in an Octet^®^ R8 instrument (Sartorius). S proteins were kept at 4 °C overnight prior performing the experiments. The assays were carried out at 10 °C in a buffer containing 20 mM HEPES pH 7.2, 150 mM NaCl and 0.005% Tween (BL buffer) and shaking was kept at 1000 rpm. Strep-tagged S proteins at 0.05 μg/mL in BL buffer were immobilized (300 s) on streptavidin biosensors (SA) hydrated in the same buffer, yielding a typical signal of ∼1.5 nm. After another 120 s equilibration of the biosensors with buffer BL to get a stable baseline, binding was assayed by adding serial 1:2 dilutions of ACE2 in the range of 0.5-15.625 μM. Association and dissociation phases lasted 120 s and 300 s, respectively. Negative drift controls were carried out without ACE2 and a 2:1 binding model was used for data fitting since it gives much more accurate fitting results than a simple 1:1 binding model data fitting using GraphPad Prism 7 (GraphPad Software, San Diego CA, USA).

The 2:1 sequential binding model described by four independent parameters was fitted to the data: first– and second-order association rates (*k_on_*_,1_ and *k_on_*_,2_) referred in the statistical models as kon1 and kon2, respectively; and first– and second-order dissociation rates (*k_off_*_,1_ and *k_off_*_,2_), referred as logkoff1 and logkoff2 (log_10_ transformed values), respectively. In addition, the corresponding equilibrium constants *K_d_*_,1_ and *K_d_*_,2_ were also computed (referred as logKd1 and logKd2; log_10_-transformed values) (Table 1).

#### 2.2.4 Thermostability assays

Thermofluor assays (Vedadi et al., 2006) were performed to evaluate the thermal stability of the selected S variants. This technique monitors changes in fluorescence of a protein-binding dye resulting from protein unfolding in solution due to a gradual increase of temperature and allows the measure of the temperature at which the increase in fluorescence is 50% of the maximum fluorescence change (*T_m_*).

The assays were performed in 20 μL of a solution of 0.1 mg/mL S protein in 10 mM Na-HEPES pH 7.2, 150 mM NaCl and a 1:1000 dilution of SYPRO Orange (Invitrogen, Carlsbad CA, USA), kept in sealed microwell plates. Each assay consisted of three replicate wells for each data point and was repeated at least twice on different days. The S proteins were incubated overnight at 37 °C prior to performing the assays (Edwards et al., 2021). The CFX Opus 96 Real-Time PCR System (BioRad, Hercules CA, USA) was used to monitor the increase in SYPRO Orange fluorescence (excitation at 470 nm; emission at 570 nm) with temperature increase at a ramp of 1 °C/min. Curve fittings and numerical calculations were performed with GraphPad Prism 7. The parameter inferred from this fitting was the S melting temperature *T_m_* (referred as MeltingT in the statistical models; Table 1)

### 2.3 Phylogenetic comparative analyses

Comparative analyses were based on a maximum-likelihood (ML) phylogenetic tree of the SARS-CoV-2 S protein sequences obtained with MEGA v12.1 (Stecher et al., 2025) and the JTT amino acid substitution model with homogeneous per site rates of substitution (Jones et al., 1992) containing the ten variants and the five reconstructed ancestral nodes (A12, A13, A14, A19, and A20). Each of these 15 taxa was treated as a terminal tip with its own phenotypic estimates. The tree was rooted at the Wuhan-Hu1 reference sequence. This polytomy, a node with three descendants one of which was an ancestral taxon, was resolved by placing the two non-ancestral descendants below a new zero-length node. This kept the ancestral taxon attached to the original node. Any remaining polytomy would have been resolved with ‘multi2di’ from the package ‘ape’ v5.8-1 (Paradis and Schliep, 2019). Zero-length branches were set to 10^−8^ and branch lengths were rescaled so that the longest root-to-tip distance equaled 1.0. Because the ancestral taxa are sampled at different depths, the tree is not ultrametric, and no time-calibration was applied.

#### 2.3.1 Phylogenetic signal

Phylogenetic signal was quantified separately for each phenotypic trait using Blomberg’s *K* and Pagel’s λ, as implemented in the package ‘phytools’ v2.5-2 (Revell, 2024). Blomberg’s *K* measures the degree to which phenotypic resemblance among taxa agrees with that expected under Brownian-motion (BM) evolution. Significance of *K* was assessed using 1,000 randomizations of trait values across the tips of the phylogeny. Pagel’s λ was estimated by ML and tested against the null hypothesis λ = 0. Trait values were standardized before analysis. To account for testing multiple traits, *P*-values obtained separately for *K* and λ were adjusted using the Benjamini–Hochberg false-discovery-rate procedure (FDR; adjusted *P* will be referred as *q* hereafter) (Benjamini and Hochberg, 1995).

These analyses were used only to characterize the magnitude and statistical support of phylogenetic dependence. They were not used to select an evolutionary model or to infer adaptive evolution.

#### 2.3.2 Phylogenetically independent contrasts and trait modules

Redundancy among potential predictors of fitness was evaluated using phylogenetically independent contrasts (PIC). Fitness was excluded from this step because it was treated as the response variable in the subsequent phylogenetic generalized least-squares (PGLS) analysis.

For each remaining trait, standardized independent contrasts were calculated using the branch lengths of the analysis tree. Pairwise Pearson correlations were then calculated between contrast vectors. Statistical significance of the pairwise correlations was evaluated using the corresponding *t*-statistic, and the resulting *P*-values were adjusted across trait pairs using the FDR procedure.

Traits were grouped into modules by hierarchical clustering of the absolute correlations between their independent contrasts. The distance between traits *i* and *j* was defined as 1 − |*r*_PIC,_*_ij_*| where *r*_PIC,_*_ij_* is the correlation between the independent contrasts of the two traits. Taking the absolute value grouped together traits showing either strong positive or strong negative evolutionary associations. Hierarchical clustering was performed using average linkage, and modules were defined by cutting the dendrogram at a height of 0.65, corresponding to an absolute PIC correlation of 0.35 at the module boundary.

#### 2.3.3 Selection of representative traits

One biologically interpretable representative was selected from each trait module before fitting the multivariable fitness model. Representatives were selected using an *a priori* hierarchy that prioritized direct and readily interpretable phenotypic measurements over secondary parameters obtained by fitting response curves. The priority order was: (*i*) maximum neutralization (NeutnMaxF and NeutvMaxF) measurements and their corresponding ED_50_ (logNeutnED50 and logNeutvED50) estimates; (*ii*) maximum affinity (AffiMaxF) and affinity-rate (logAffiRate) measurements; (*iii*) melting temperature (MeltingT); (*iv*) dissociation constants (logKd1 and logKd2); (*v*) association and dissociation rates (kon1, logkoff1, kon2, and logkoff2); (*vi*) syncytium area (SyncArea) and plaque growth (PlaqueGrowth); and (*vii*) Hill coefficients (NeutnHill and NeutvHill) and affinity half-time (AfffiHalfT).

Within each module, the first available trait in this hierarchy was retained. Consequently, representative selection did not depend on the association of a trait with fitness, its *P*-value, or the result of the subsequent PGLS analysis. This procedure reduced collinearity while preserving variables with direct biological interpretations.

#### 2.3.4 PGLS analysis of fitness

Associations between phenotypic traits and fitness were evaluated using PGLS, implemented with ‘gls’ in the R package ‘nlme’ v3.1-169 (Pinheiro and Bates, 2023) and a Pagel’s λ correlation structure generated with ‘corPagel’ in the package ‘ape’ v5.8-1.

Because the dataset contained only 15 taxa, the multivariable model was restricted to a maximum of three predictors and was required to retain at least four residual degrees of freedom. When more than three trait modules were identified, module representatives were provisionally ranked according to the absolute *t*-statistic from separate univariate PGLS models. The three highest-ranking representatives were carried forward to the multivariable model. This ranking was used only to constrain model dimensionality and was not interpreted as an independent hypothesis test.

Variance inflation factors (VIF) were calculated for the provisional set of predictors. When the largest VIF was 5 or greater, the predictor with the largest VIF was removed, and VIFs were recalculated. This procedure continued until all retained predictors had VIF < 5. Pagel’s λ was estimated using bounded profile likelihood rather than unconstrained optimization within ‘gls’. Models were fitted over an initial grid spanning 0 ≤ λ ≤ 1, in increments of 0.02. The region surrounding the grid value with the highest log-likelihood was subsequently refined by one-dimensional numerical optimization. For every candidate value of λ, the correlation structure was held fixed while the regression model was fitted by ML. This procedure prevented the optimizer from exploring values of λ that produced invalid or nonpositive-definite phylogenetic correlation matrices.

The final model reported regression coefficients, standard errors, *t*-statistics, *P*-values, the profile-likelihood estimate of λ, residual degrees of freedom, maximum VIF, log-likelihood, AIC, and BIC. The profiled λ parameter was included when calculating AIC and BIC.

#### 2.3.5 Evolutionary-model comparison

The evolutionary dynamics of each phenotypic trait were evaluated with the package ‘OUwie’ v3.0.3 (Beaulieu et al., 2012). Three models were fitted to standardized trait values: (*i*) BM1, describing Brownian motion evolution with a single evolutionary rate parameter (Hansen and Martins, 1996); (*ii*) Ornstein-Uhlenbeck describing evolution toward a single phenotypic optimum shared by all lineages (OU1) (Hansen, 1997); and (*iii*) OUM, describing evolution toward multiple phenotypic optima in predefined evolutionary regimes, while retaining common values of the strength of attraction, α, and stochastic variance, σ^2^, across regimes (Beaulieu et al., 2012).

The predefined regimes were based on the sampled ancestral variants Wuhan-Hu1, A12, A13, A14, A19, and A20. Wuhan-Hu1 defined the root regime, and each sampled ancestral variant initiated its corresponding descendant regime. Regime states were propagated through internal nodes and recorded as node labels in the phylogeny supplied to ‘OUwie’. All tip and internal-node regime assignments were checked for missing values before model fitting.

For each trait, support for the three models was evaluated using the small-sample corrected AIC (AICc). Differences in AICc and Akaike weights were calculated relative to the best-supported model. BM1 was included as a baseline model of unconstrained stochastic evolution, whereas the principal comparison for evaluating regime-specific phenotypic optima was OU1 *vs*. OUM. In particular, support for OUM over OU1 was interpreted as evidence that the predefined regimes were associated with different phenotypic optima.

Models allowing regime-specific strengths of attraction or evolutionary variances were not fitted because the number of parameters required by such models was excessive relative to the 15 terminal taxa.

The statistical support for regime-specific optima was further evaluated using a parametric bootstrap comparing OU1 with OUM. The bootstrap was performed only for traits for which both models produced finite AICc values and the fitted OU1 model returned finite, positive estimates of α and σ^2^, together with a finite estimate of the common optimum θ.

For each eligible trait, 1,000 datasets were simulated on the observed phylogeny under the fitted OU1 null model. The covariance between the simulated values of tips *i* and *j* was calculated from the fitted OU process as

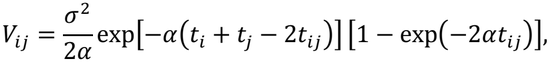

where *t_i_* and *t_j_* are the root-to-tip distances and *t_ij_* is the shared root-to-most-recent-common-ancestor distance (Hansen, 1997; O’Meara and Beaulieu, 2014). Each simulated dataset was fitted with both OU1 and OUM. Improvement of OUM over OU1 was expressed as Δ_OU1 – OUM_ =AICc_OU1_ – AICc_OUM_, so that positive values indicated support for OUM. The bootstrap *P*-value was calculated as

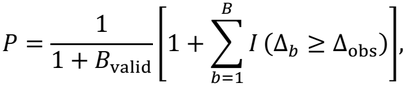

where function *I*(·) counts the number of simulations in which Δ is greater than the observed value, and *B*_valid_ is the number of simulations for which both models were fitted successfully. This formulation included a one-count correction and excluded simulations with failed or non-finite model fits. Bootstrap *P*-values were adjusted across traits using the FDR procedure. The 95th percentile of the null distribution of the AICc improvement was also recorded as a trait-specific reference threshold.

Evidence for a regime-specific optimum was therefore based primarily on three concordant quantities: a lower AICc for OUM than for OU1, a positive observed Δ_OU1–OUM_ improvement, and an FDR adjusted bootstrap result supporting an improvement greater than expected under the fitted OU1 null model.

Support for OUM was interpreted as evidence that the predefined evolutionary regimes were associated with different phenotypic optima. Because the regimes were specified from the phylogenetic placement of sampled ancestral variants, rather than from independent environmental categories, such support was described as evidence for regime-specific phenotypic optima or shifts in phenotypic optima. Model support alone was not considered direct proof of adaptive evolution.

All statistical analyses described above were done in R v4.6.0 under RStudio v2026.11.0+203 (Posit PBC, Boston MA, USA). Plots were generated using ‘ggplot2’ v4.0.3.

## 3. Results

We first describe the phylogenetic scaffold used in all analyses (Section 3.1) and then follow the analytical pipeline in the order in which it was applied: the strength of phylogenetic signal in each trait (Section 3.2), the covariation among traits and its modular organization (Section 3.3), the phenotypic correlates of relative fitness (Section 3.4), and the evidence for lineage-specific phenotypic optima (Section 3.5).

### 3.1 Phylogenetic framework and phenotypic dataset

The ML tree of the S glycoprotein (Fig. 1) contained 15 tips: the ten pre-Omicron variants and the five reconstructed ancestral variants (A12, A13, A14, A19, and A20), each treated as a terminal taxon with its own phenotypic measurements. After its single polytomy was resolved, the tree was fully bifurcating (14 internal nodes) and rooted at Wuhan-Hu1. Because the ancestral variants are sampled at different depths, the tree was not ultrametric. Thirteen branches had zero length and were set to 10^−8^ (Section 2.3). All 15 tips were matched to the phenotypic dataset, which comprised 19 traits (Table 1).

**Figure 1.**
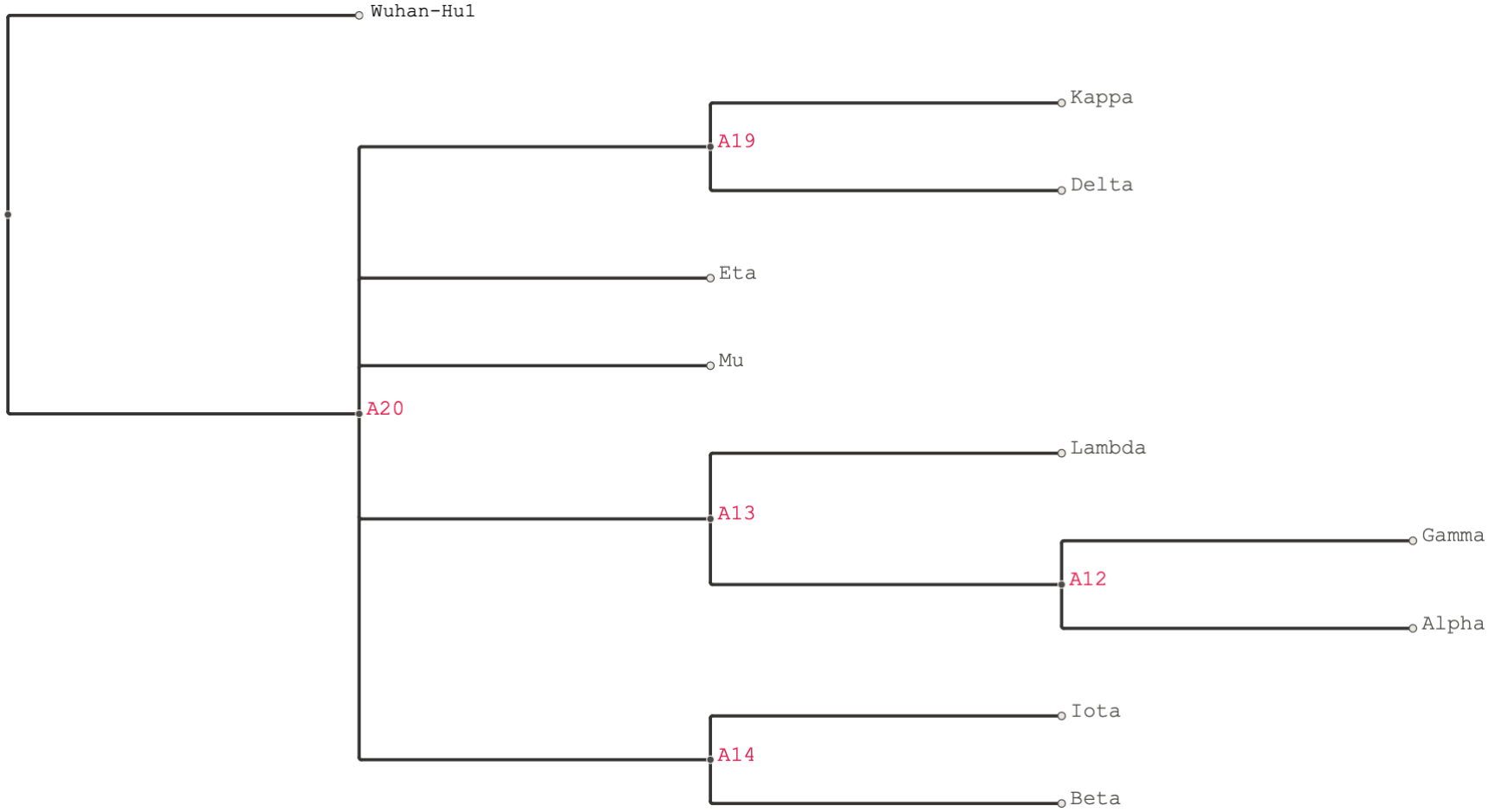
Maximum-likelihood tree topology obtained from the 10 pre-Omicron variants of the S glycoprotein and their inferred ancestors (indicated in red).

The small number of taxa, and the presence of many zero-length branches that place closely related taxa at virtually the same position in the tree, limit the statistical power of every analysis below. We therefore emphasize the consistency of patterns across analyses and the magnitude of effects over individual *P*-values.

### 3.2 Measured traits show modest phylogenetic signals

Phylogenetic signal varied widely among the 19 traits but was generally weak (Table 2). Blomberg’s *K* ranged from 0.1201 (logNeutvED50) to 1.1048 (MeltingT) and was below 1 for every trait except MeltingT, *i.e*., closely related variants were, overall, not more similar than expected under random drift (Brownian motion). Only two traits showed nominally significant signal in both statistics: thermal stability (MeltingT; *K* = 1.1048, *P* = 0.0330; λ = 0.9999, *P* = 0.0147) and the initial amount of functional ACE2 estimated in the cell-fusion assay (AffiMaxF; *K* = 0.8222, *P* = 0.0460; λ = 0.8593, *P* = 0.0275). Relative fitness (*K* = 0.7554, *P* = 0.0660; λ = 0.9999, *P* = 0.0532) and the maximum ACE2 binding rate in the cell-fusion assay (logAffiRate; *K* = 0.6498, *P* = 0.1150; λ = 0.9221, *P* = 0.0682) approached significance, and the half-time to receptor saturation (AffiHalfT) showed a similar but weaker tendency (*K* = 0.5732, λ = 0.8025). After FDR correction, however, no trait had significant signal (*q* ≥ 0.3135 for *K* and *q* ≥ 0.2608 for λ), so the ranking in Table 2 should be read as descriptive.

**Table 2.** Phylogenetic signal (Blomberg’s *K* and Pagel’s λ) of the 19 phenotypic traits measured for the 15 S protein variants. Traits are ordered by decreasing *K*.

| **Trait** | ***K*** | ***P* (*K*)**<sup>1</sup> | ***q* (*K*)** | **λ** | ***P* (λ)**<sup>2</sup> | ***q* (λ)** |
|---|---|---|---|---|---|---|
| MeltingT | 1.1048 | 0.0330 | 0.3135 | 0.9999 | 0.0147 | 0.2608 |
| AffiMaxF | 0.8222 | 0.0460 | 0.3135 | 0.8593 | 0.0275 | 0.2608 |
| NeutvMaxF | 0.8119 | 0.1380 | 0.3746 | 0.0001 | 1.0000 | 1.0000 |
| kon1 | 0.8100 | 0.2100 | 0.4988 | 0.0001 | 1.0000 | 1.0000 |
| logkoff2 | 0.7570 | 0.0630 | 0.3135 | 0.0001 | 1.0000 | 1.0000 |
| Fitness | 0.7554 | 0.0660 | 0.3135 | 0.9999 | 0.0532 | 0.3240 |
| logAffiRate | 0.6498 | 0.1150 | 0.3746 | 0.9221 | 0.0682 | 0.3240 |
| AffiHalfT | 0.5732 | 0.1270 | 0.3746 | 0.8025 | 0.1360 | 0.5167 |
| PlaqueGrowth | 0.4880 | 0.2760 | 0.5244 | 0.0001 | 1.0000 | 1.0000 |
| NeutnHill | 0.4688 | 0.2510 | 0.5244 | 0.9999 | 0.3332 | 1.0000 |
| logKd2 | 0.3971 | 0.3160 | 0.5458 | 0.0001 | 1.0000 | 1.0000 |
| logkoff1 | 0.3327 | 0.4180 | 0.6618 | 0.0001 | 1.0000 | 1.0000 |
| NeutvHill | 0.2241 | 0.7570 | 0.8989 | 0.0001 | 1.0000 | 1.0000 |
| logKd1 | 0.2205 | 0.6910 | 0.8989 | 0.0001 | 1.0000 | 1.0000 |
| kon2 | 0.2194 | 0.7360 | 0.8989 | 0.0001 | 1.0000 | 1.0000 |
| SyncArea | 0.2165 | 0.7510 | 0.8989 | 0.0001 | 1.0000 | 1.0000 |
| logNeutnED50 | 0.1556 | 0.8860 | 0.9230 | 0.0001 | 1.0000 | 1.0000 |
| NeutnMaxF | 0.1445 | 0.8680 | 0.9230 | 0.0001 | 1.0000 | 1.0000 |
| logNeutvED50 | 0.1201 | 0.9230 | 0.9230 | 0.0001 | 1.0000 | 1.0000 |

<sup>1</sup>*P*-values for *K* were obtained from 1,000 randomizations of trait values across the tips.
<sup>2</sup>*P*-values for λ from a likelihood-ratio test against λ = 0.
*q:* FDR-adjusted *P*-value across the 19 traits.

At the other extreme, the ML estimate of λ collapsed to zero for 13 of the 19 traits: five of the six neutralization traits (all except NeutnHill), the six *in vitro* binding-kinetic parameters (kon1, logkoff1, logKd1, kon2, logkoff2, and logKd2), syncytium area (SyncArea) and plaque growth (PlaqueGrowth). For some of them *K* was nevertheless moderate (NeutvMaxF and kon1, *K* = 0.8119; logkoff2, *K* = 0.7570), indicating that the two statistics capture different aspects of phylogenetic dependence in this small tree, and that lack of significant signal should not be equated with lack of phylogenetic structure.

### 3.3 Trait covariation is organized into five modules that cut across assays

To describe how traits covaried independently of shared ancestry, we computed PICs for the 18 traits other than Fitness, giving 153 pairwise correlations (Fig. 2). Fourteen correlations were significant after FDR correction (*q* ≤ 0.0388) and 40 at the nominal level (*P* ≤ 0.0513). The strongest was between the two parameters of the cell-fusion binding curve, logAffiRate and AffiHalfT (*r*_PIC_ = −0.9896, *q* < 0.0001), an expected redundancy given that both are derived from the same fitted curve. The second strongest linked two *in vitro* kinetic parameters, kon2 and logKd1 (*r*_PIC_ = −0.8876, *q* = 0.0017), despite *k_on_*_,2_ is not involved in the computation of *K_d_*,_1_.

**Figure 2.**
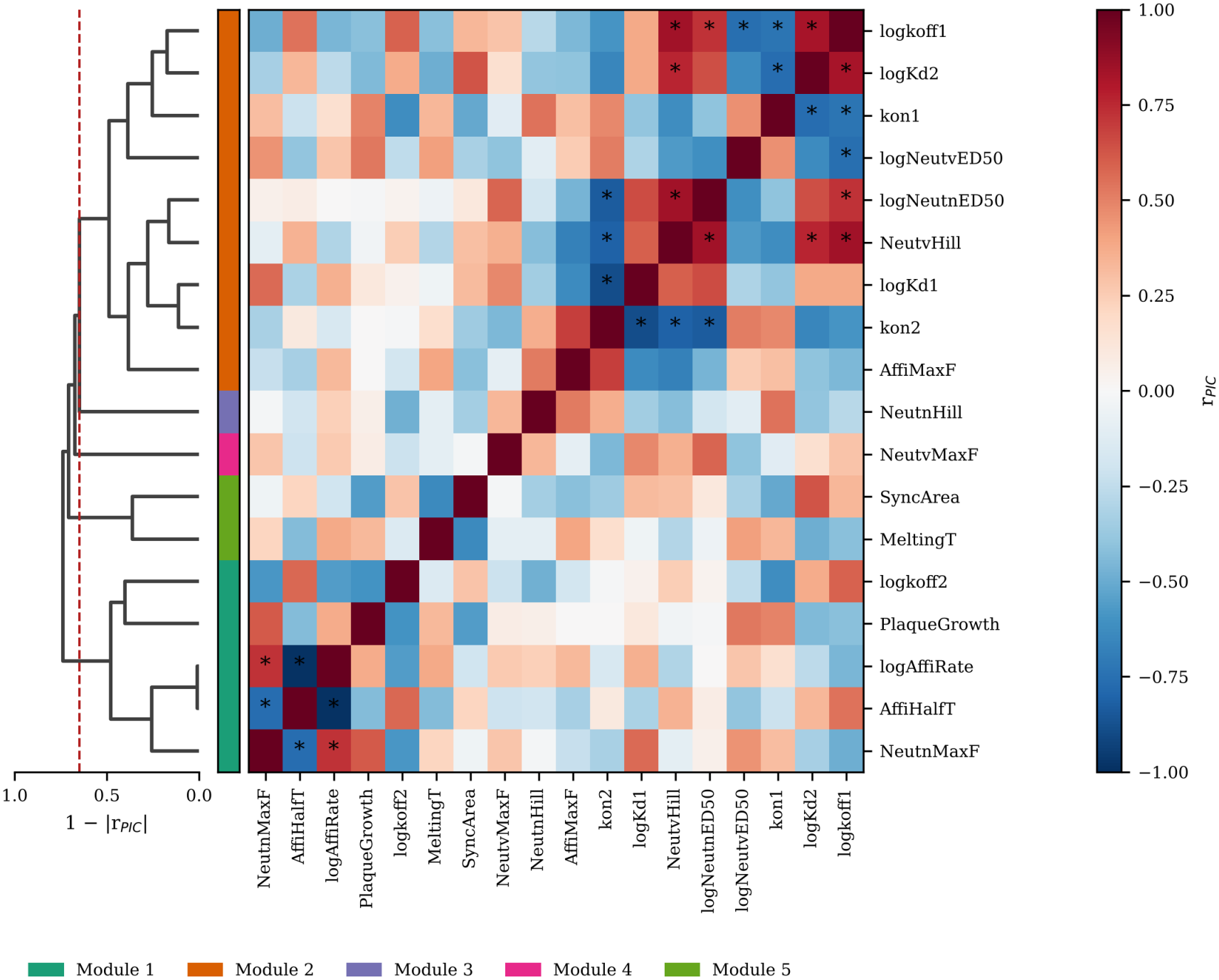
Correlations among phylogenetically independent contrasts (PIC) for the 18 traits other than Fitness. Traits are ordered by average-linkage hierarchical clustering of 1 − |*r*_PIC_|; the dashed line marks the cut height (0.65) that defines the five modules (colored bar). Asterisks indicate FDR-significant correlations (*q* ≤ 0.0388).

Eight of the 14 significant correlations connected traits measured in different assays. Six linked *in vitro* binding kinetics with neutralization traits: logkoff1 with NeutvHill (*r*_PIC_ = 0.8364, *q* = 0.0067), logNeutnED50 (*r*_PIC_ = 0.7241, *q* = 0.0388) and logNeutvED50 (*r*_PIC_ = −0.7513, *q* = 0.0271); kon2 with logNeutnED50 (*r*_PIC_ = −0.8324, *q* = 0.0067) and NeutvHill (*r*_PIC_ = −0.8096, *q* = 0.0098); and logKd2 with NeutvHill (*r*_PIC_ = 0.7636, *q* = 0.0252). Two more linked cell-based ACE2 binding (AffiHalfT and logAffiRate) with the maximum neutralization by sera from naïve individuals (NeutnMaxF; *r*_PIC_ = −0.7635, *q* = 0.0252 and *r*_PIC_ = 0.7220, *q* = 0.0388, respectively). The other six significant correlations were within assays: five among binding parameters and one between logNeutnED50 and NeutvHill (*r*_PIC_ = 0.8366, *q* = 0.0067). In contrast, MeltingT, SyncArea, AffiMaxF, PlaqueGrowth, NeutvMaxF, and NeutnHill were not part of any FDR-significant pair; even the correlation between MeltingT and SyncArea, the strongest involving either trait, was not significant after correction (*r*_PIC_ = −0.6368, nominal *P* = 0.0143, *q* = 0.1085).

Average linkage clustering of 1 − |*r*_PIC_|, cut at a height of 0.65, partitioned the 18 traits into five modules (Fig. 2, Table 3). Module 1 (five traits) grouped the cell-based ACE2 binding rate and half-time with maximum neutralization by naïve sera, the second-order dissociation rate and plaque growth. Module 2, the largest (nine traits), combined the *in vitro* kinetic and equilibrium constants (kon1, logkoff1, logKd1, kon2, and logKd2) with AffiMaxF, NeutvHill, and the *ED*_50_ of both serum types. NeutnHill (Module 3) and NeutvMaxF (Module 4) each formed a module of their own, *i.e*., their contrasts were on average only weakly correlated (|*r*_PIC_| < 0.35) with those of the other modules, whereas Module 5 paired MeltingT with SyncArea. Applying the *a priori* hierarchy described in Section 2.3.3 selected one representative per module: NeutnMaxF, logNeutnED50, NeutnHill, NeutvMaxF, and MeltingT.

**Table 3.** Trait modules defined by hierarchical clustering of the PIC correlations and the representative trait selected from each module.

| **Module** | ***n*** | **Traits** | **Representative trait** |
|---|---|---|---|
| 1 | 5 | AffiHalfT, logAffiRate, logkoff2, NeutnMaxF, PlaqueGrowth | NeutnMaxF |
| 2 | 9 | AffiMaxF, kon1, kon2, logKd1, logKd2, logkoff1, logNeutnED50, logNeutvED50, NeutvHill | logNeutnED50 |
| 3 | 1 | NeutnHill | NeutnHill |
| 4 | 1 | NeutvMaxF | NeutvMaxF |
| 5 | 2 | MeltingT, SyncArea | MeltingT |

### 3.4 Fitness is associated with neutralization by naïve and vaccinee sera

We then asked which of the modules identified above are associated with relative fitness (competition against Wuhan-Hu1). Of the five module representatives, the three with the highest absolute *t*-statistic in univariate PGLS models of Fitness (NeutvMaxF, NeutnMaxF and NeutnHill) were carried into the multivariable model; the representatives of Module 2 (logNeutnED50) and Module 5 (MeltingT) ranked lower and were not retained. Collinearity among the retained predictors was negligible (maximum VIF = 1.1671), so none was removed. The profile-likelihood estimate of Pagel’s λ was 1, the upper bound of the search range, which corresponds to residual covariance following BM, in line with the high λ estimated for Fitness itself (Section 3.2).

Two predictors were associated with Fitness (*n* = 15 variants, 11 residual d.f.; log-likelihood = −20.4956, AIC = 52.9951, and BIC = 57.2434). Maximum neutralization by sera from vaccinated individuals (NeutvMaxF) was positively associated with fitness (coefficient ±1 SE = 3.0588 ±1.3731; *t* = 2.2277, *P* = 0.0477), whereas maximum neutralization by sera from naïve individuals (NeutnMaxF) was negatively associated with it (−4.9388 ±2.0325; *t* = −2.4299, *P* = 0.0334). The Hill exponent of the naïve-serum neutralization curve (NeutnHill) contributed nothing (−0.0190 ±1.0022; *t* = −0.0189, *P* = 0.9853).

These associations are borderline, are not corrected for multiple testing and were obtained after a data-driven reduction of the predictor set; and thus, they should therefore be considered exploratory. Because the representatives of Modules 2 and 5 were not included in the final model, the analysis does not rule out contributions to fitness from the kinetic, stability or syncytium-formation traits they stand for.

### 3.5 Regime-specific phenotypic optima

Finally, we asked whether trait evolution was better described by a single phenotypic optimum or by different optima in different parts of the tree. The five reconstructed ancestors defined six regimes: Wuhan-Hu1 (root), A12 (Alpha, Gamma, and A12), A13 (Lambda, Eta, Mu, and A13), A14 (Beta, Iota, and A14), A19 (Delta, Kappa, and A19), and A20, which contains only itself. The Wuhan-Hu1 and A20 regimes therefore each include a single taxon.

According to AICc, the OUM model (regime-specific optima) was the best-supported model for 11 of the 19 traits, OU1 (single optimum) for six (NeutvHill, logAffiRate, AffiHalfT, kon2, logkoff2, and logKd1), and BM1 for two (NeutnMaxF and logNeutnED50) (Table 5). The parametric bootstrap, however, supported regime-specific optima for only nine of the 11 OUM-preferred traits: AffiMaxF, MeltingT, NeutnHill, kon1, logkoff1, logKd2, SyncArea, PlaqueGrowth, and Fitness (*P* = 0.0010, *q* = 0.0021 for all nine). For NeutvMaxF (*P* = 0.1109, *q* = 0.2107) and logNeutvED50 (*P* = 0.5984, *q* = 0.9474), the improvement of OUM over OU1 did not exceed that expected under the OU1 null model. For the remaining eight traits, OU1 fitted better than OUM in seven (observed improvement negative; *P* ≥ 0.9750), and the improvement was positive but not significant for logNeutnED50 (*P* = 0.3427, *q* = 0.5919).

**Table 5.** Support for regime-specific phenotypic optima (OUM) *vs.* a single optimum (OU1) for the 19 traits. Traits are ordered by increasing *P*.

| **Trait** | **Best model (AICc)<sup>1</sup>** | **ΔAICc<sub>OU1–OUM</sub>** | ***P*<sup>2</sup>** | ***q*** | **OUM supported<sup>3</sup>** |
|---|---|---|---|---|---|
| AffiMaxF | OUM | 1.236×10<sup>19</sup> | 0.0010 | 0.0021 | Yes |
| Fitness | OUM | 7.585×10<sup>21</sup> | 0.0010 | 0.0021 | Yes |
| kon1 | OUM | 3.142×10<sup>18</sup> | 0.0010 | 0.0021 | Yes |
| logKd2 | OUM | 4.064×10<sup>18</sup> | 0.0010 | 0.0021 | Yes |
| logkoff1 | OUM | 6.301×10<sup>16</sup> | 0.0010 | 0.0021 | Yes |
| MeltingT | OUM | 3.393×10<sup>18</sup> | 0.0010 | 0.0021 | Yes |
| NeutnHill | OUM | 1.469×10<sup>19</sup> | 0.0010 | 0.0021 | Yes |
| PlaqueGrowth | OUM | 7.589×10<sup>18</sup> | 0.0010 | 0.0021 | Yes |
| SyncArea | OUM | 6.536×10<sup>17</sup> | 0.0010 | 0.0021 | Yes |
| NeutvMaxF | OUM | 2.540×10<sup>10</sup> | 0.1109 | 0.2107 | No |
| logNeutnED50 | BM1 | 1.680×10<sup>6</sup> | 0.3427 | 0.5919 | No |
| logNeutvED50 | OUM | 1.670×10<sup>6</sup> | 0.5984 | 0.9475 | No |
| NeutnMaxF | BM1 | –4.074×10<sup>10</sup> | 0.9750 | 1.0000 | No |
| NeutvHill | OU1 | –1.241×10<sup>11</sup> | 0.9780 | 1.0000 | No |
| AffiHalfT | OU1 | –4.854×10<sup>20</sup> | 1.0000 | 1.0000 | No |
| kon2 | OU1 | –8.145×10<sup>15</sup> | 1.0000 | 1.0000 | No |
| logAffiRate | OU1 | –8.813×10<sup>21</sup> | 1.0000 | 1.0000 | No |
| logKd1 | OU1 | –5.889×10<sup>15</sup> | 1.0000 | 1.0000 | No |
| logkoff2 | OU1 | –1.868×10<sup>18</sup> | 1.0000 | 1.0000 | No |

<sup>1</sup>Best model: model with the lowest AICc among BM1, OU1, and OUM. ΔAICc<sub>OU1–OUM</sub> positive values favor OUM.
<sup>2</sup>*P* was obtained from 1,000 parametric bootstrap simulations; *q* = FDR-adjusted *P*.
<sup>3</sup>OUM was considered supported when AICc<sub>OUM</sub> < AICc<sub>OU1</sub>, ΔAICc > 0 and *q* < 0.05.

Support for regime-specific optima was not restricted to traits with detectable phylogenetic signal. It included four of the six traits with λ > 0.8 (AffiMaxF, MeltingT, NeutnHill, and Fitness), which is expected because the regimes are nested within the phylogeny, but also five traits for which λ collapsed to zero (kon1, logkoff1, logKd2, SyncArea, and PlaqueGrowth). Conversely, the cell-fusion binding parameters logAffiRate and AffiHalfT, despite their high λ, were best described by a single optimum. Among the six neutralization traits, only NeutnHill showed bootstrap-supported regime-specific optima.

Two caveats apply to these results. First, AICc values were of extreme magnitude (|AICc| ∼ 10^21^), and for the nine supported traits the observed improvements exceeded the 95th percentile of the null distribution by several orders of magnitude. Values of this kind are typical of numerically unstable likelihood surfaces, probably caused here by the small number of taxa, the zero-length branches and the single-taxon regimes, which allow the OUM optimum to fit those tips almost exactly. We therefore base our conclusions on the direction of the model ranking and on the bootstrap outcome, and not on the magnitude of the AICc differences. Second, the regimes were defined from the position of the sampled ancestors and not from independent ecological or immunological categories, so the results indicate that phenotypic optima differ among these lineages but do not by themselves demonstrate adaptive evolution.

In summary, the S phenotypes showed limited and statistically fragile phylogenetic signal, strongest for thermal stability, cell-based ACE2 availability and fitness; they clustered into five modules in which *in vitro* binding kinetics, cell-based binding and neutralization parameters covaried across assays; relative fitness was associated, in opposite directions, with maximum neutralization by sera from vaccinated and from naïve individuals; and nine traits, including fitness, were better described by lineage-specific optima than by a single optimum.

## 4. Discussion

Our comparative analysis of 15 pre-Omicron S glycoprotein variants and 19 S-mediated traits yielded four main results. First, phylogenetic signal was generally modest and statistically fragile: thermal stability, cell-based ACE2 availability, fitness, and the cell-based binding rate ranked highest, but no trait remained significant after FDR correction. Second, phylogenetically independent contrasts grouped the 18 non-fitness traits into five modules that crossed assay boundaries, particularly linking ACE2-binding kinetics with neutralization parameters. Third, an exploratory PGLS model associated relative fitness in opposite directions with maximum neutralization by vaccinee and naïve sera. Fourth, bootstrap-supported comparisons favored lineage-specific phenotypic optima for nine traits, including fitness, thermal stability, cell-based ACE2 availability, syncytium formation, and viral spread. Thus, pre-Omicron S evolution appears phenotypically modular and lineage dependent, while shared ancestry alone explains only a limited fraction of the observed variation.

The weak overall phylogenetic signal is important because it argues against a simple interpretation in which closely related S variants necessarily have similar phenotypes. Only MeltingT and AffiMaxF were nominally significant under both Blomberg’s *K* and Pagel’s λ, and these signals disappeared after correction across 19 traits. Fitness and logAffiRate showed similar but weaker tendencies. Conversely, λ approached zero for most neutralization traits, all six *in vitro* binding-kinetic parameters, syncytium area, and plaque growth. In a tree this small, however, failure to detect signal is not evidence that ancestry is irrelevant. *K* and λ, quantify different properties of trait distribution, and their estimates can diverge under realistic evolutionary processes (Blomberg et al., 2003; Revell et al., 2008). The appropriate conclusion is therefore descriptive: stability, cell-based ACE2 binding, and fitness were the traits most consistent with phylogenetic dependence, whereas most other traits varied substantially among nearby lineages.

The contrast analysis revealed that this variation was nevertheless structured. Fourteen of 153 pairwise PIC correlations remained significant after FDR correction, and more than half joined traits measured in different assays. In particular, several *in vitro* association, dissociation, and equilibrium parameters covaried with neutralization ED_50_ or Hill coefficients, while the cell-based ACE2 binding rate and half-time covaried with maximum neutralization by naïve sera. These cross-assay associations suggest that changes in receptor engagement and antibody sensitivity were not entirely independent dimensions of pre-Omicron Spike evolution, consistent with the overlapping structural and functional constraints governing ACE2 binding and antibody recognition (Greaney et al., 2021; Koehler et al., 2021; Mannar et al., 2021; Xue et al., 2024). At the same time, some of the strongest correlations occurred between parameters estimated from the same fitted curve, emphasizing why dimensional reduction based on biological interpretability was necessary before modeling fitness.

Hierarchical clustering summarized the covariance structure into five modules. The largest two combined binding and neutralization variables, whereas NeutnHill and NeutvMaxF each formed separate modules and MeltingT clustered with SyncArea. This organization does not imply that every trait within a module shares a single molecular mechanism. Rather, it identifies sets of traits whose evolutionary changes were correlated across the sampled branches. The pairing of thermal stability and syncytium formation is biologically plausible because conformational stability can influence the transitions required for membrane fusion (Ebel et al., 2022; Rajah et al., 2022; White et al., 2023), but their pairwise correlation was not significant after correction and should be treated as a module-level hypothesis rather than a demonstrated mechanistic link. More broadly, the modules show that assay categories are not equivalent to evolutionary dimensions: parameters measured in different experimental systems can carry overlapping phylogenetic information.

The PGLS analysis provides a tentative connection between these modules and relative fitness. Maximum neutralization by vaccinee sera was positively associated with fitness, whereas maximum neutralization by naïve sera was negatively associated with fitness; the Hill coefficient for naïve-serum neutralization had no detectable contribution. The opposing coefficients indicate that the two serum panels captured different aspects of S phenotype rather than a single axis of antibody sensitivity. Their biological interpretation requires caution because the model was based on only 15 variants, the effects were borderline, the predictor set was reduced using univariate rankings, and the two other module representatives were not included in the final model. In addition, fitness was measured in a recombinant VSV competition system and therefore represents performance in a defined cell-culture context, not epidemiological fitness in human populations. These associations are best viewed as hypotheses for targeted validation with larger variant panels and independent serum cohorts. More generally, this result supports the view that viral fitness is shaped by the joint action of multiple phenotypic components, including receptor interactions and immune-recognition phenotypes, rather than by any single trait. Similar conclusions have been reached using biophysically grounded models of SARS-CoV-2 evolution that successfully predict variation in variant fitness from combinations of S properties (Wang et al., 2024).

The evolutionary-model comparisons add a complementary result. Nine traits showed concordant support for lineage-specific optima by AICc ranking and parametric bootstrap: AffiMaxF, MeltingT, NeutnHill, kon1, logkoff1, logKd2, SyncArea, PlaqueGrowth, and Fitness. This set spans receptor binding, stability, neutralization-curve shape, fusion, spread, and competitive performance, suggesting that lineage differentiation was distributed across several functional levels rather than confined to immune escape. Notably, support for multiple optima did not require a high estimate of phylogenetic signal: some supported traits had lambda near zero, whereas logAffiRate and AffiHalfT showed relatively high lambda but favored a single optimum. This distinction is expected because phylogenetic signal measures resemblance associated with shared ancestry, while OU model comparison asks whether predefined regimes are associated with different trait means under a specific evolutionary model. Neither result alone identifies the selective cause of a shift.

The OUwie results must nevertheless be interpreted conservatively. The tree contains only 15 terminal taxa, 13 near-zero branches, and two regimes represented by a single taxon. These features can produce unstable likelihood surfaces and allow a multi-optimum model to fit individual observations too closely, as reflected by the extreme AICc values. The parametric bootstrap reduced reliance on raw AICc differences, but it does not remove sensitivity to the regime definitions or tree geometry. Moreover, the regimes were derived from the placement of reconstructed ancestors rather than from independent ecological, antigenic, or host categories. We therefore interpret the supported OUM fits as evidence of lineage-associated phenotypic differentiation, not as direct proof of adaptive evolution or as estimates of externally defined adaptive peaks.

Taken together, the results replace a single-axis view of pre-Omicron S glycoprotein evolution with a modular one. Binding and neutralization traits often changed together, yet most individual traits were not strongly conserved along the phylogeny; fitness showed exploratory associations with distinct neutralization measurements; and several functional traits differed among lineage regimes. The practical implication is that prediction from sequence relatedness or from any single assay will be limited. Larger panels that include more intermediates, denser sampling within regimes, and independent ecological annotations will be needed to test whether the modules identified here generalize and to distinguish lineage history from selection. Within the present dataset, the most defensible conclusion is that early S diversification involved coordinated but lineage-specific changes across receptor engagement, antibody sensitivity, stability, fusion, spread, and fitness.

## Data availability

Raw data and R code are available at Zenodo under doi https://doi.org/10.5281/zenodo.24370382.

## Supplementary data

Supplementary Table S1 is available at Zenodo under doi https://doi.org/10.5281/zenodo.24370382.

## Acknowledgements

We thank Francisca de la Iglesia for excellent technical support. Ivan Andreu-Moreno, Jérémy Dufloo, Julia Hillung, and Rafael Sanjuán for sharing materials and help with transfection experiments.

